# *paq-1*, a novel mobilizable Paraquat resistance gene, drives herbicide-mediated co-selection of Antimicrobial Resistance

**DOI:** 10.64898/2026.12.22.774968

**Authors:** Hamza Makoudi, Aïcha Hamieh, Hanane Zerrouki, Linda Hadjadj, Lucile Pinault, Vicky Merhej, Tram Vo, Anamika Kritiyakan, Kittipong Chaisiri, Serge Morand, Jean-Marc Rolain, Sophie Alexandra Baron

**Author notes:** These authors equally contributed to the work (Hamza Makoudi, Aïcha Hamieh). **Corresponding author :** Sophie Alexandra Baron, Aix Marseille Univ, APHM, MEPHI, IHU Méditerranée Infection, Faculté de Médecine et de Pharmacie, 19-21 boulevard Jean Moulin, 13385 Marseille CEDEX 05, France.

## Abstract

Antimicrobial resistance (AMR) is increasingly recognized as a One Health challenge, yet the contribution of agricultural pesticides to the co-selection of antibiotic resistance remains poorly understood. Investigating pesticide resistance among *Klebsiella* spp. isolated from pesticide-exposed farmers in Thailand, we identified *paq-1*, a novel plasmid-borne major facilitator superfamily efflux gene conferring high-level, paraquat-specific resistance. *paq-1* is embedded within mobilizable composite transposons and frequently co-localizes with a *mer* operon, the sulfonamide-resistance gene *sul1*, and a class II 5-enolpyruvylshikimate-3-phosphate synthase (EPSPS) gene (*aroAII*). AroAII is a functional, glyphosate-insensitive EPSPS conferring a growth advantage under glyphosate, illustrating how a single mobile element couples two distinct routes of resistome evolution. Phylogenomic analyses indicate a recent environmental origin for both genes, followed by rapid horizontal dissemination across diverse Proteobacteria from clinical, agricultural and food-associated sources. Experimental conjugation demonstrated that paraquat exposure alone increased plasmid transfer nearly 40-fold and co-selected sulfonamide resistance in the absence of any antibiotic. In public genomes, *paq-1* co-occurred with clinically important resistance genes, including carbapenemases. The detection of both genes in food products imported into France underscores their dissemination through the global food chain. Together, these findings provide direct experimental evidence that agricultural herbicides can accelerate the spread of clinical antibiotic resistance.

**Graphical TOC:** 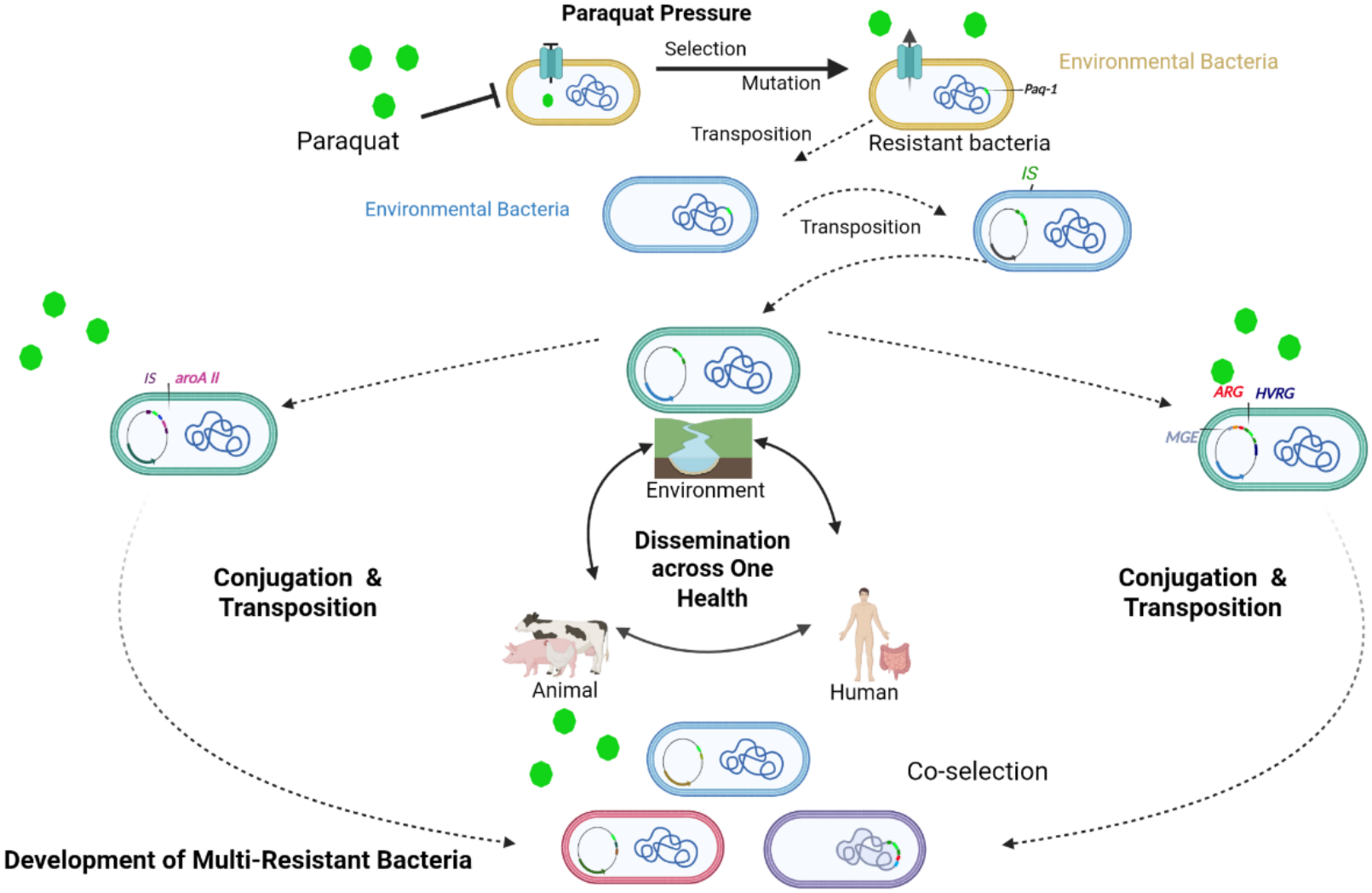

## Introduction

Antimicrobial resistance (AMR) is a major global health threat, increasingly understood within a One Health framework linking human, animal and environmental compartments ^1,2^. Although AMR is a natural phenomenon, its dissemination has been accelerated by the overuse of antimicrobials, both in human medicine and in animal husbandry, where antibiotics have long been used as growth promoters^1,3–5^. The role of livestock farming is well documented, the most striking example being the *mcr-1* colistin-resistance gene, mobilized and disseminated from animal to human pathogens following the massive veterinary use of colistin^6–8^. In contrast, the interplay between crop cultivation and the emergence of AMR in humans remains poorly understood: contaminated food and water contribute to the spread of resistance, yet the agricultural drivers of this dissemination are still largely uncharacterized ^9^.

Pesticides are applied worldwide at a scale of millions of tonnes annually (3.73 million tons in 2023), herbicides representing roughly half of this volume ^10^. Several share chemical features with antimicrobials, such as glyphosate, and sub-lethal exposure has been shown to modulate bacterial susceptibility ^11^, suggesting that agrochemicals may act as underappreciated selective pressures on the bacterial resistome. Among herbicides, paraquat (methyl viologen) is one of the most widely used: valued for its rapid, non-selective action, it has been applied for more than sixty years, and although its acute human toxicity has led to bans in more than 70 countries, it remains extensively used elsewhere ^12^. Paraquat acts as a redox cycler, diverting electron flow to generate reactive oxygen species that cause lethal oxidative damage ^13^.

We previously isolated *Klebsiella* spp. from the stools of healthy, pesticide-exposed farmers in Thailand, a country where agriculture represents a major economic sector, and observed strains with high glyphosate MICs ^14^. Here we determined their susceptibility to six widely used pesticides and identified the underlying resistance mechanisms. We then traced their evolutionary origin and tested experimentally whether pesticide exposure can co-select for antibiotic resistance.

## Materials and Methods

### Human strains

In a previous study, we isolated 306 Gram-negative clinical isolates from stool samples of healthy humans living in the Nan Province in Thailand. *Klebsiella* species showed the highest glyphosate MICs. We randomly selected nine strains of *Klebsiella* spp. in this study to evaluate their MICs to the most widely used pesticides. A *K. pneumoniae* ATCC 13883 type strain was used as control.

### Minimum Inhibitory Concentration testing

The MICs of six pesticides frequently used by farmers in this province (paraquat, cypermethrin, abamectin, butachlor, glyphosate and atrazine), one quaternary ammonium compound (benzalkonium chloride) and two antiseptics (chlorhexidine and triclosan) (Sigma-Aldrich, Burlington, MA, USA) were determined. These pesticides were selected based on a questionnaire administered to study participants (unpublished data). MICs were determined using the broth microdilution method, according to European Committee on Antimicrobial Susceptibility Testing (EUCAST) guidelines v5.0 ^15^. The MICs of 28 antibiotics (listed in Table S2) were determined using the E-test method (bioMérieux, Marcy-l’Étoile, France) and interpreted according to EUCAST recommendations (EUCAST v15.0). The contribution of efflux to paraquat resistance was assessed by comparing the MIC with and without CCCP (10 µg/mL), a protonophore that dissipates the proton motive force thereby impairs the energy supply required for active transport.

### Whole-genome sequencing and bioinformatics analysis

Whole-genome sequencing (WGS) was performed using a hybrid approach combining short-read MiSeq (Illumina Inc., San Diego, CA, USA) and long-read GridION (Oxford Nanopore Technologies, Oxford, UK) platforms to achieve complete, circularized plasmid reconstructions. Initial read quality was assessed using FastQC v0.12.1. Reads were assembled with Unicycler v0.5.1, and assemblies were validated using QUAST v5.3.0. After contaminants removal, genomes were annotated using Prokka v1.14.6.

Species identification was confirmed via the Type (Strain) Genome Server (TYGS; https://tygs.dsmz.de/), and sequence types (STs) were assigned using the Institut Pasteur MLST database (https://bigsdb.pasteur.fr/) specifically for the *K. pneumoniae* complex and PubMLST (https://pubmlst.org/). Acquired antimicrobial resistance genes (ARGs) and plasmid replicons were identified using Abricate v0.7 against the ResFinder and PlasmidFinder databases, respectively.

Mobile genetic elements (MGEs) were characterized using the ISfinder (https://isfinder.biotoul.fr/) and TnCentral v2 (https://tncentral.ncc.unesp.br/) databases. Comparative genomic analyses and genetic environment mapping were performed using Proksee (https://proksee.ca/) and Easyfig v2.2.5.

### Phylogenetic analyses

Homologues of Paq-1 were retrieved from the NCBI non-redundant protein database using blastP, and reference sequences of the SmvA/MFS transporter family were obtained fromTransportDB 2.0^16^ and the Transporter Classification Database^17^. To reduce redundancy, sequences sharing 100% amino acid identity were collapsed to a single representative, yielding 55 unique sequences. Amino acid sequences were aligned with MAFFT v7.526 using the iterative refinement algorithm L-INS-i (--maxiterate 1000 --localpair). A maximum-likelihood phylogeny was inferred with IQ-TREE v3.1.2, with the best-fitting substitution model selected by ModelFinder according to the Bayesian information criterion (LG+F+G4; Gamma shape α = 1.05). Branch support was assessed using 1,000 ultrafast bootstrap replicates (UFBoot) and 1,000 replicates of the SH-aLRT test; branches were considered well supported when UFBoot ≥ 95% and SH-aLRT ≥ 80%. The tree was rooted using the divergent SmvA homologues as an outgroup and visualized in the Interactive Tree of Life (iTOL) v7.6.

Because *paq-1* and its closest homologues were identical at the amino acid level, a nucleotide phylogeny was additionally reconstructed to resolve finer relationships. To capture the full range of divergence while limiting redundancy, homologues were sampled across the entire identity gradient (from near-identical to ∼65% amino acid identity) and dereplicated at 99.5% nucleotide identity, retaining one representative per group (n = 37). Coding sequences were aligned at the codon level with MACSE v2.07, frameshift characters were converted to gaps, and poorly aligned columns were removed with trimAl v1.5.rev1 (-gt 0.2), discarding columns with more than 80% gaps. A maximum-likelihood phylogeny was inferred with IQ-TREE v3.1.2, using a partitioned model with the three codon positions defined as separate partitions and the best-fitting models selected by ModelFinder (BIC; -m MFP+MERGE). Branch support was assessed as above. Because the full SmvA reference set proved too heterogeneous to form a monophyletic outgroup, rooting was performed on a restricted set of closely related SmvA sequences (*Bordetella* spp. and *Pseudomonas aeruginosa* PAO1 SmvA), and was independently verified by midpoint rooting, which yielded a congruent root. To distinguish genuine phylogenetic support from bootstrap inflation at short internal branches, likelihood-based site concordance factors (sCF) were computed in IQ-TREE v3.1.2 (--scfl) over 100 quartets per branch; branches whose sCF approached the ∼33% value expected under random resolution were considered unresolved.

The compositional signature of *paq-1* was assessed by computing its overall GC content and its GC content at the third codon position (GC3), which were compared with the genomic GC content of the host genera. Genetic context (chromosomal versus plasmid location and flanking insertion sequences) was determined from the complete genomes harbouring *paq-1*. The inferred environmental origin of the gene was based on the convergence of three independent criteria — the affiliation of the most basal lineages, the compositional bias (GC3), and the ecological distribution of homologues — rather than on tree topology alone, given the limited resolution of the deepest nodes.

For *aroAII*, homologues were retrieved from the NCBI non-redundant protein database using blastP and sampled to cover the taxonomic and ecological diversity of the family (n = [42]). Bifunctional homologues (prephenate dehydrogenase/EPSPS fusions) were trimmed to their EPSPS domain by pairwise alignment against the AroAII query, so that all sequences were homologous over their full length. The class II reference CP4 EPSPS (*Agrobacterium* sp. CP4) was added, and two class I EPSPS (*K. pneumoniae* and *Salmonella* Typhimurium) were included as outgroup.

Sequences were aligned with MAFFT v7.526 (L-INS-i) and poorly aligned columns were removed with trimAl v1.5.rev1 (-gt 0.2). A maximum-likelihood phylogeny was inferred with IQ-TREE v3.1.2 under the Q.PFAM+I+G4 substitution model selected by ModelFinder (BIC), with 1,000 ultrafast bootstrap and 1,000 SH-aLRT replicates, and site concordance factors were computed as above (--scfl, 100 quartets per branch). The tree was rooted on the class I outgroup and visualized in iTOL v7.6. EPSPS class assignment was independently confirmed using EPSPSClass ^18^.

### Cloning, heterologous expression and purification of the class II EPSPS

For protein expression, either the *paq-1* gene, together with its *tetR* regulator, or the *aroAII* gene was codon-optimized for *E. coli* and cloned into the pET-9a expression vector (GenScript Biotech, Netherlands). Each plasmid carried a kanamycin resistance gene as a selectable marker. Electrocompetent *E. coli* BL21(DE3) was transformed with the recombinant constructs and screened on LB agar supplemented with 50 µg/mL kanamycin. Protein overexpression was then induced by adding 1 mM isopropyl β-D-1-thiogalactopyranoside (IPTG).

Transformants carrying pET-9a-*aroAII* were grown in ZYP-5052 auto-inducing medium at 37°C until OD_600_=0.6, then shifted to 20°C for 20h. Cells were harvested by centrifugation, resuspended in 50 mM Tris pH 8, 300 mM NaCl, and lysed by lysozyme/DNase I treatment followed by sonication. The clarified supernatant was purified on a StrapTrap XT column (Cytiva) and purified using an AKTA avant system (Cytiva). Purity was verified by SDS-PAGE, protein identity confirmed by MALDI-TOF of the obtained bands, and concentration determined with a Nanodrop 2000c spectrophotometer (Thermo Scientific).

### Bacterial conjugation assays under paraquat pressure

To evaluate the horizontal transferability of paraquat resistance, bacterial conjugation assays were performed under paraquat selective pressure. The donor strain was one of the strains carrying *paq-1* gene, *Klebsiella aerogenes* Q6065, harbors a conjugative IncFIB(K) plasmid and exhibits resistance to paraquat while remaining susceptible to sodium azide. The recipient strain, *Escherichia coli* J53, is characterized by a low paraquat MIC and intrinsic resistance to sodium azide.

Briefly, donor and recipient strains were grown overnight in TSB at 37 °C and mixed at a 1:1 ratio. The mixture was incubated for 72 h at 37 °C, with or without 400 µg/mL paraquat, to maintain selective pressure. After incubation, 100 µL of the mixture was plated onto selective LB agar supplemented with 250 µg/mL paraquat and 250 µg/mL sodium azide. Plates were incubated at 37 °C for 72 h. The conjugation frequency was calculated as the ratio of transconjugants to the total number of recipients. Successful plasmid transfer in the transconjugants was verified by qPCR targeting the *paq-1* gene, using the specific primers listed in Supplementary Table 1. All experiments were performed in duplicate, and the mean transfer rate was determined for each condition.

### EPSPS enzymatic activity and glyphosate inhibition

The class II EPSPS, encoded by a synthetic, tagged *aroA* (class II) gene, was expressed from a pET-9a vector (GenScript) and purified as detailed in the “Cloning and purification of the class II EPSPS” section. EPSPS activity was assessed by quantifying the inorganic phosphate (Pi) released during the reaction, using the malachite green colorimetric assay^19^. A standard calibration curve was established in triplicate with KH₂PO₄ as the Pi source (0–200 µM); absorbance at 660 nm was linear up to 100 µM (A₆₆₀ = 0.0175 × [Pi], R² = 0.998).

Reactions were carried out in a 96-well plate format, in a total volume of 50 µL, in 50 mM HEPES (pH 7.5), 150 mM KCl and 2 mM DTT. The reaction mixture containing shikimate-3-phosphate (S3P), phosphoenolpyruvate (PEP), buffer, water and, where applicable, glyphosate, was prepared first, and the reaction was initiated by adding the EPSPS enzyme (1 µM final). After incubation for 4 min at 28 °C, the reaction was stopped by adding 235 µL of a 3:1 (v/v) malachite green/ammonium molybdate solution; 100 µL of citrate solution was added 1 min later, and absorbance was read at 660 nm after full colour development (stable for at least 30 min).

Enzyme activity was first characterized by varying the PEP concentration (0–1.5 mM) at a fixed S3P concentration (1 mM); based on the resulting saturation profile, 1 mM PEP was used in subsequent assays. Glyphosate inhibition was evaluated at fixed substrate concentrations (S3P and PEP, 1 mM each) with increasing glyphosate concentrations (0, 1, 2.5, 5, 10 and 19 mM). Glyphosate stock solutions were neutralized with KOH to pH 7 prior to use. All assays were performed in duplicate. The percentage of inhibition was calculated relative to the glyphosate-free reaction, and the apparent IC₅₀ was determined by fitting a four-parameter dose–response (Hill) model.

### Food samples collection

A total of 159 food samples was collected from supermarkets in France on 16^th^ June 2022. These products are imported from various countries (Table S6). The sampled foods included raw and canned cereals (such as rice, corn, and soybeans), sauces (primarily soy sauce), vegetables, and fruits. All sample collection procedures were conducted in accordance with the Nagoya Protocol on Access to Genetic Resources and the Fair and Equitable Sharing of Benefits Arising from their Utilization.

### Molecular screening in clinical and food samples

Total DNA was extracted from strains isolated from Thai worker and food samples using the EZ1 kit (Qiagen GmbH, Germany). We performed qPCR screening for *paq-1* and *aroAII* genes using specific primers (Table S7).

Positive food samples underwent an enrichment step in Trypticase Soy broth (TSB) (bioMérieux) at 37°C for 24 h before being plated onto Luria–Bertani (LB) agar (Becton Dickinson, Le Pont-de-Claix, France). Selectivity was maintained by adding either 250 mg/L paraquat or 16 mg/ml glyphosate to recover positive isolates. After 24–48 h of incubation, individual colonies were identified using Matrix-Assisted Laser Desorption/Ionization Time-Of-Flight Mass Spectrometry (MALDI-TOF MS; Bruker Daltonik, Bremen, Germany). Genes presence was re-confirmed in all isolates by qPCR.

### Plasmid curing

Elevated temperature (45°C) was used for plasmid curing of *Klebsiella* spp. strains ^20^. The plasmid curing was controlled by the absence of *paq-1* gene by qPCR. The qPCR of the chromosomally encoded *bla*SHV gene was used as a positive control ^21^.

### GenBank accession numbers

Genomic assemblies of bacteria used in this study have been deposited on NCBI dataset under the project number PRJNA1088173 (Genome accession numbers: Q6071, JBBHEM000000000; Q6073, JBBHEL000000000; Q6065, JBBHEI000000000; Q8259, JBBHEE000000000).

## Results

### Pesticides MIC determination and identification of a new mobilizable paraquat resistance gene, named *paq-1*

We determined the MICs of six pesticides — abamectin, atrazine, butachlor, cypermethrin, glyphosate-based herbicide (GBH) and paraquat on nine *Klebsiella* spp. strains randomly selected from our previous work and one control strain (*K. pneumoniae* ATCC 13883). These pesticides are frequently used by farmers in this province and were selected on the basis of a questionnaire administered to study participants (unpublished data). Of the ten strains tested, four exhibited high paraquat MICs, ranging from 512 to 1,024 µg/mL, compared with 32 µg/mL for the control and the remaining strains. The GBH MICs were 16 mg/mL for all strains, and the MICs of the other pesticides (abamectin, atrazine, cypermethrin and butachlor) were all >1,024 µg/mL (Table 1).

**Table 1:** Pesticides minimum inhibitory concentrations (MIC) for all strains tested.

|  |  |  | **Minimum Inhibitory Concentration** |  |  |  |  |  |
| ***Bacterial species*** | **Origin** | **Strain number** | **PAR** | **GBF** | **ABA** | **ATRA** | **CYPR** | **BUTA** |
|---|---|---|---|---|---|---|---|---|
| *K. quasipneumoniae* | TF | Q7925 | 2,048 | 16 | >1,024 | >1,024 | >1,024 | >1,024 |
| *K. quasipneumoniae* | TFΔ | Q7925- ΔTn (QA3754) | 64 | 16 | >1,024 | >1,024 | >1,024 | >1,024 |
| *K. quasipneumoniae* | TH | Q6073 | 1,024 | 16 | >512 | >512 | >512 | >512 |
| *K. quasipneumoniae* | TH | Q8259 | 512 | 16 | >512 | >512 | >512 | >512 |
| *K. pneumoniae* | TH | Q6071 | 512 | 16 | >512 | >512 | >512 | >512 |
| *K. pneumoniae* | TH | QA3787 | 1,024 | 16 | >512 | >512 | >512 | >512 |
| *K. aerogenes* | TH | Q6065 | 1,024 | 16 | >512 | >512 | >512 | >512 |
| *K. variicola* | TH | QA3431 | 1,024 | 16 | >512 | >512 | >512 | >512 |
| *E. sichuanensis* | LF | QA4224 | 4,096 | 8 | >512 | >512 | >512 | >512 |
| *E. hormaechei* | TF | QA4225 | 4,096 | 8 | >512 | >512 | >512 | >512 |
| *E. hormaechei* | TF | QA4226 | 4,096 | 8 | >512 | >512 | >512 | >512 |
| *E. hormaechei* | TF | QA4227 | 4,096 | 8 | >512 | >512 | >512 | >512 |
| *E. coli* | IV | Bl21 | 128 | 2 | >512 | >512 | >512 | >512 |
| *E. coli* | IV | Bl21 + *paq-1* | 2,048 | 2 | >512 | >512 | >512 | >512 |
| *E. coli* | IV | J53 | 128 | 2 | >512 | >512 | >512 | >512 |
| *E. coli* | IV | J53 + pTKQ6065 | 2,048 | 2 | >512 | >512 | >512 | >512 |
| *E. coli* | IV | J53 + pTKQA3431 | 2,048 | 2 | >512 | >512 | >512 | >512 |
| *E. coli* | IV | J53 + pTKQ7925 | 1,024 | 2 | >512 | >512 | >512 | >512 |

**ABA**: Abamectin; **ATRA**: Atrazine; **BUTA**: Butachlore; **CYPR**: Cypermethrin; **GBF**: glyphosate-based formulation; **IV**: In vitro isolate; **PARA**: paraquat; **TH**: Thailand Human isolate, **TF**: Thailand Food isolate, **LF**: Laos Food isolate; MIC of all molecules in µg/mL except for GBF-MIC in mg/mL. **pTKQ6065**: Q6065 plasmid, **pTKQA3431**: QA3431 plasmid, **pTKQ7925**: QA7925 plasmid.

We sequenced the whole genomes of the nine strains and focused our analyses on the four strains with paraquat MICs ≥ 512 µg/mL. These corresponded to one *K. aerogenes* ST4 (Q6065), two *K. quasipneumoniae* ST4627 (Q8259) and ST9813 (Q6073) and one *K. pneumoniae* ST6544 (Q6071) (Supplementary Table S1). All four carried an IncFIB(K) plasmid (Table 2) harbouring an uncharacterized *qacA*-like gene predicted to encode a major facilitator superfamily (MFS) transporter, absent from the genomes of the strains with low paraquat MICs. As MFS transporters export quaternary ammonium compounds and antiseptics, and paraquat is a dicationic quaternary nitrogen compound structurally related to these substrates, we hypothesized that these transporters may contribute to paraquat resistance.

**Table 2:** Main features of plasmid-mediated *paq-1* and *aroAII* genes in strains isolated in our study 21.

| Strain | Strain | Plasmid length (kb) | GC% | Replicon 1 (BBH plasmidfinder (%Identity) | Replicon 2 (BBH plasmidfinder (%Identity) | Predicted mobility | Resistance gene |
|---|---|---|---|---|---|---|---|
| *K. aerogenes* | Q6065 | 167.8 | 50.92 | IncFIB(K)pCAV1099-114) (96.25%) | IncFII(pAR0022) (81.65%) | conjugative |  |
| *K. pneumoniae* | Q6071 | 141.5 | 52.02 | IncFIB(K) (98.93%) | IncFII(pAR0022) (81.88%) | conjugative |  |
| *K. pneumoniae* | QA3787 | 145.6 | 51.46 | IncFIB(K)(pCAV1099-114) (95.89%) | IncFII(pAR0022) (80.73%) | conjugative | Arsenic resistance |
| *K. variicola* | QA3431 | 115.3 | 52.86 | IncFII(pKP91) (100%) | IncFIB(K)(pCAV1099-114) (96.07%) | conjugative | Mercury resistance, *sul1*, *aadA2* |
| *K. quasipneumoniae* | Q6073 | 137.3 | 52.10 | IncFIB(K) (98.93%) | IncFII(pAR0022) (81.88%) | conjugative |  |
| *K. quasipneumoniae* | Q8259 | 145.6 | 51.46 | IncFIB(K)(pCAV1099-114)) (95.89%) | IncFII(pKP91) (84.55 %) | conjugative | Arsenic resistance |
| *K. quasipneumoniae* | Q7925 | 154.5 | 52.02 | IncFIB(K) (99.11%) | IncFII(pAR0022) (81.65%) | conjugative | Arsenic resistance |
| *K. quasipneumoniae* | QA3754 | 139 | 51.05 | IncFIB(K) (99.11%) | - | conjugative | Arsenic resistance |
| *E. sichuanensis* | QA4224 | 90.37 | 52.14 | repB(R1701) (92.78%) | - | mobilizable |  |
| *E. hormaechei* | QA4225 | 114.6 | 54.31 | IncFIB(pB171) (87.4%) | IncFII(pAR0022) (85.06%) | conjugative | Mercury resistance, *sul1*, *aadA2* |
| *E. hormaechei* | QA4226 | 114.6 | 54.31 | IncFIB(pB171) (87.4%) | IncFII(pAR0022) (85.06%) | conjugative | Mercury resistance, *sul1*, *aadA2* |
| *E. hormaechei* | QA4227 | 114.6 | 54.31 | IncFIB(pB171) (87.4%) | IncFII(pAR0022) (85.06%) | conjugative | Mercury resistance, *sul1*, *aadA2* |

To test whether efflux was involved, the paraquat MIC was measured with and without an efflux pump inhibitor: in the presence of CCCP, it decreased 4-fold for *K. aerogenes* Q6065 and 2-fold for *K. pneumoniae* Q6071. To confirm the role of the *qacA*-like gene, it was expressed with its *tetR* regulator in *E. coli* BL21 from a pET-9a plasmid, resulting in a 16-fold increase in the paraquat MIC (from 128 to 2,048 µg/mL) (Table S2). We designated this gene *paq-1*, in reference to paraquat. The *paq-1* coding sequence is 1,512 bp (504 codons), with an overall GC content of 63.8% and a third codon-position GC content of 74.8%. Substrate specificity was assessed by measuring the MICs of six pesticides, twenty-eight antibiotics, dyes (acridine orange and ethidium bromide), antifungal (Fluconazole and amphotericin B), three antiseptics and other compounds (nicotine, NAD and omeprazole): no MIC change was observed for any compound in the presence or absence of *paq-1*, indicating a high specificity for paraquat (Table S2).

The IncFIB plasmids harbouring *paq-1* carried a complete conjugative apparatus (*tra* operon). Conjugation of Q6065 with *E. coli* J53, occurred at transfer rates of 2.7 × 10⁻⁶ to 4.5 × 10⁻⁶ and transconjugants showed a similar 16-fold increase in paraquat MIC (confirmed by qPCR), with no change for the other compounds tested. Conversely, a curing procedure (repeated passages at 45 °C) applied to six *paq*-*1-*positive strains yielded a *paq-1*-negative derivative in a single isolate. Whole-genome sequencing of this derivative confirmed loss of the ∼15-kbp transposon carrying *paq-1*, rather than of the entire IncF plasmid, which was associated with a 32-fold decrease in paraquat MIC (from 2,048 to 64 µg/mL); other pesticides MICs remained unchanged (Table 1).

### An additional plasmid-borne class II *aroA* copy with low glyphosate susceptibility

We identified an additional *aroA* copy, encoding a class II 5-enolpyruvylshikimate-3-phosphate synthase (EPSPS, the target of glyphosate) ^22^, in the four *paq-1*-positive strains. Class I EPSPS enzymes are highly glyphosate-sensitive whereas class II enzymes display reduced sensitivity. The ten *Klebsiella* spp. isolates carried a chromosomal class I EPSPS; the additional class II *aroA* sequence shared only 31–32% amino acid identity with it (93% coverage). The *aroAII* coding sequence is 1,305 bp (435 codons), with an overall GC content of 60.8% and a GC3 of 70.8%. It was located on the same transposon as *paq-1*, on the IncFIB plasmid. Neither overexpression of *aroAII* in *E. coli* nor excision of the transposon altered the glyphosate MIC (Table 1). We then assessed the activity of this class II EPSPS by quantifying inorganic phosphate (Pi) release ^19^. Recombinant AroAII was catalytically active, releasing Pi in a PEP-dependent manner: production increased with PEP concentration and reached a plateau above 0.75 mM, consistent with substrate saturation (1 mM PEP was used thereafter). Glyphosate inhibited the enzyme in a concentration-dependent manner, but substantial inhibition was reached only at high concentrations (14.9%, 31.2%, 40.9%, 54.0% and 68.9% at 1, 2.5, 5, 10 and 19 mM, respectively), corresponding to an apparent IC₅₀ of ≈ 9.5 mM (Hill fit, R² = 0.997; at 1 mM PEP) (Figure 1). This low inhibitory potency agrees with the assignment of AroAII to class II EPSPS by sequence analysis ^23^.

**Figure 1:**
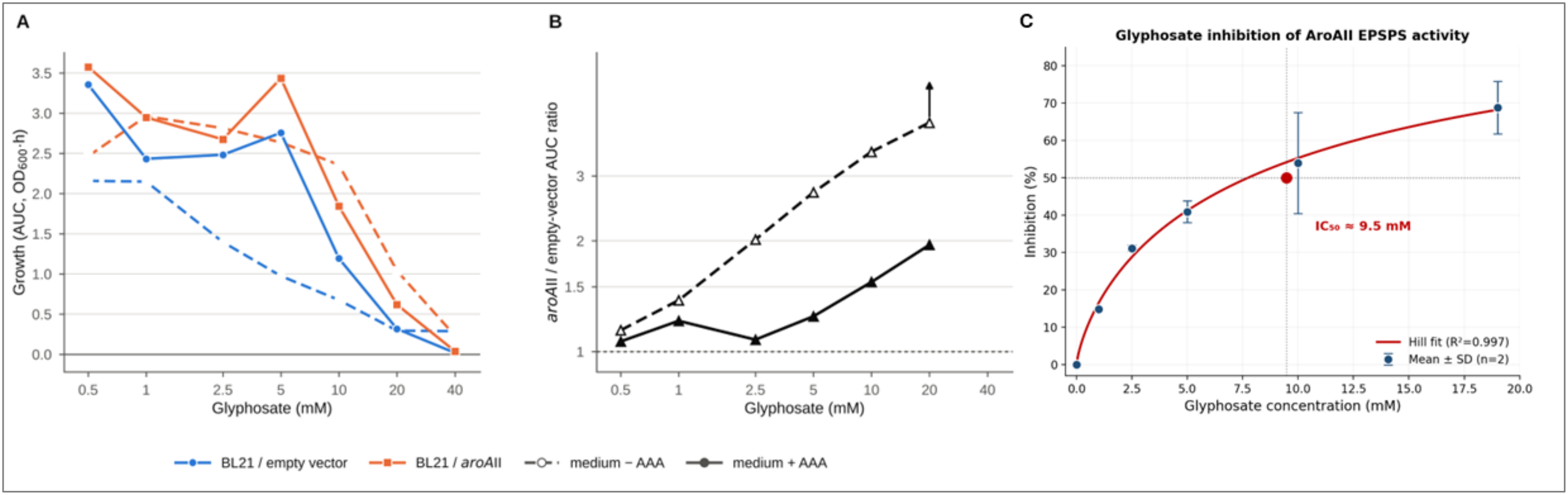
Effect of aromatic amino acid supplementation on the aroAII-conferred growth advantage of E. coli BL21 under glyphosate. **(A)** Growth, measured as the area under the blank-corrected OD600 curve over 22 h (AUC), as a function of glyphosate concentration, for BL21 carrying the aroAII-expressing plasmid (orange squares) or the empty vector (blue circles), in minimal medium lacking (dashed lines, open symbols) or supplemented with (solid lines, filled symbols) aromatic amino acids. **(B)** Ratio of the aroAII to the empty-vector AUC in each medium; the dotted line at 1 indicates no advantage. **C)** Glyphosate inhibition of AroAII (class II EPSPS) activity: aroAII activity was measured by malachite green assay at increasing glyphosate concentration. A four-parameter dose-response fit yielded an appearance IC₅₀ of ≈ 9.5 mM, with substantial inhibition occurring only at higher glyphosate concentration. The individual growth curves at each glyphosate concentration are provided in Supplementary data (Figure S3, S4).

Growth of *E. coli* BL21 carrying the *aroAII*-expressing plasmid or the empty vector was monitored for 22h at increasing glyphosate concentrations, in minimal medium with and without aromatic amino acids, and quantified as the area under the blank-corrected OD600 curve (means of three replicates). Without aromatic amino acids, *aroAII* conferred an advantage that increased with glyphosate concentration, from 1.2-fold at 0.5 mM to 4.5-fold at 10 mM; at 20 mM only the *aroAII*-bearing strain grew (Figure 1). Supplementation restored growth of the empty-vector strain and reduced this advantage to 1.1- to 1.3-fold below 5 mM and 2.0-fold at 20 mM. Growth of both strains was abolished at 40 mM.

### Dissemination of the *paq-1* and *aroAII* genes in a One Health setting

#### Clinical isolates from Thai farmers

We screened by qPCR the 306 human strains previously isolated from farmers in Thailand. Beyond the four index strains, two further *paq-1*-positive strains were identified: one *K. pneumoniae* strain (QA3787) and one *K. variicola* strain (QA3431); QA3787 was also positive for *aroAII*. Paraquat MICs ranged from 512 to 1,024 µg/mL (Table 1).

#### Asian food samples collected in France

Given the likely environmental origin of *paq-1*, we assessed its presence in food purchased from Asian supermarkets in Marseille, France. Of 159 samples, 57% (n = 90) were of Asian origin, including 26% (n = 41) from Thailand. Five samples were *paq-1-*positive, two also *aroAII-*positive: *Boesenbergia pandurata* (Chinese ginger; *paq-1*- and *aroAII*-positive), *Solanum torvum* (green eggplant), *Azadirachta indica* (sadao leaf) and *Zea mays* (baby corn), all from Thailand, and *Musa acuminata* (banana flower; *paq-1*- and *aroAII*-positive) from Laos. Selective culture yielded one *K. quasipneumoniae* strain (Q7925) and one *Enterobacter sichuanensis* strain (QA4224), both positive for *paq-1* and *aroAII*, as well as three *Enterobacter hormaechei* strains (QA4225, QA4226, QA4227) positive for *paq-1* only. Paraquat MICs ranged from 512 to 4,096 µg/mL, the highest values being observed for *Enterobacter* species (Table 1).

#### Genetic environment in the strains of this study

*paq-1* was located on six different IncFIB on one RepB plasmid types of 90.4 kb (min 90.4 – max 145.6) across the twelve strains (Table 2, Figure S1) and was invariably linked to *tetR* (a transcriptional regulator gene), carried by one of two distinct composite transposons (Figure 2). The first carried three insertion sequences — two IS26 and one IS21 — together with *aroAII* and was highly conserved in eight strains of human and food origin. In the second, *paq-1* was associated with two IS6100 (IS6 family), a *sul1* gene (sulphonamides resistance), a *mer* operon (mercury resistance), an *emrE* gene (SMR-family efflux pump), an *ant1* gene (streptomycin resistance) and a Tn3-family transposase (TnAs2); this transposon was conserved in four strains (Figure 2).

**Figure 2:**
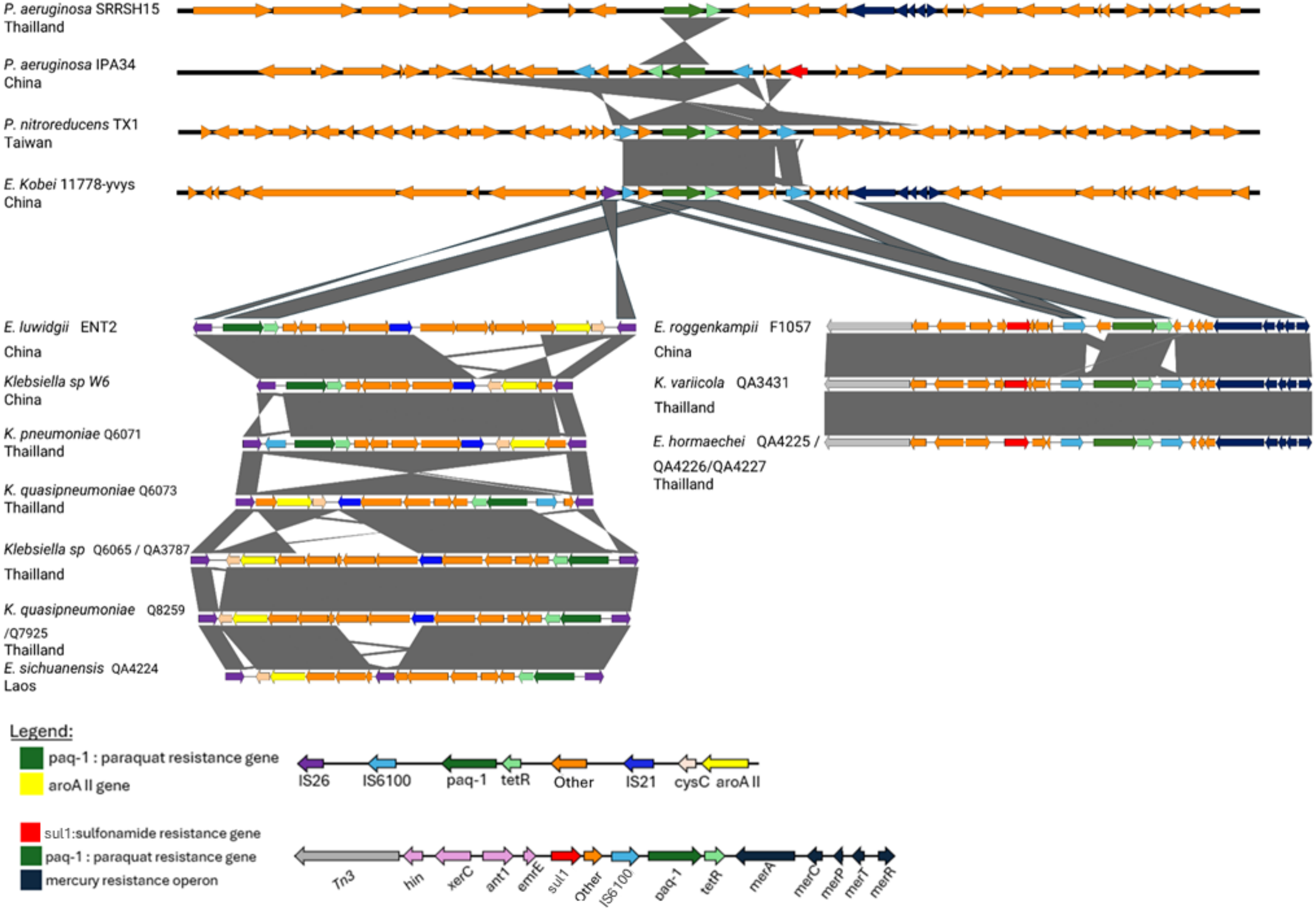
Genetic environment of the mobile *paq-1* gene within the first and second transposons of the strains isolated in this work and comparison with genetic environment of this same gene on available genomes in NCBI 22

### Dissemination in Gram negative bacteria from public databases

To assess the dissemination of *paq-1* across publicly available genomes, the Paq-1 protein and its coding sequence were searched against NCBI databases. A blastP against nr returned 58 sequences sharing ≥80% amino acid identity over ≥80% coverage; this number was stable across thresholds (52 at ≥95% identity) and clearly separated from the broader, divergent MFS family (<70% identity). These sequences spanned at least 18 bacterial genera and included seven “multispecies” RefSeq entries representing >40 additional strains, indicating an essentially identical Paq-1 protein across a wide taxonomic range. Homologues spanned Gamma-, Beta- and Alphaproteobacteria, including clinically relevant Enterobacterales and *Pseudomonas*, but also numerous environmental, soil- and plant-associated genera (Table S3). Because protein records lack reliable metadata, genomic and ecological distribution was examined among complete genomes: highly conserved *paq-1* was detected in 47 complete genomes, of which 44 shared ≥99.9% nucleotide identity, and 5 carried two copies (Table S3). Where metadata were available, these genomes originated from both clinical (N=19) and environmental sources (N=24), the latter including water, soil and, notably, numerous plant- and food-associated samples. Isolates spanned 13 genera and a broad geographical range dominated by Asian countries (N=31) with collection dates from 1999 to 2024. Overall, *paq-1* is widely disseminated across diverse Proteobacteria and is not restricted to clinical settings, being frequently associated with environmental and agricultural niches.

For *aroAII*, 87 hits at 100% coverage and identity were found across six genera dominated by *Klebsiella* (N=65, 74.7%), *Enterobacter* (N=15, 17,2%); 75% (N=66) were from clinical samples and 59.8% (N=52) from Asian countries (Table S4).

### Evolutionary origin of *paq-1* and *aroAII*

A maximum-likelihood phylogeny confirmed that Paq-1 belongs to the SmvA family of MFS efflux pumps and that sequences did not cluster by species but were interspersed across genera, consistent with horizontal dissemination (Figure S2). To investigate its origin, we reconstructed a phylogeny from a codon-based alignment of *paq-1* with a homologue spanning the full identity range, with the divergent SmvA family as outgroup (Figure 3). While several intermediate clades were well supported, the deepest nodes could not be reliably resolved: despite high ultrafast bootstrap values, their site concordance factors (sCF) approached the ∼33% expected by chance, indicating little phylogenetic signal. This lack of resolution is itself informative - the expected signature of a very recent and extensive horizontal dissemination, in which *paq-1* has spread across distantly related genera before accumulating enough substitutions to record its history. Consistently, the gene was essentially identical (0–2 nucleotide differences) across genera as divergent as *Pseudomonas*, *Enterobacter*, *Klebsiella* and *Pantoea*.

**Figure 3:**
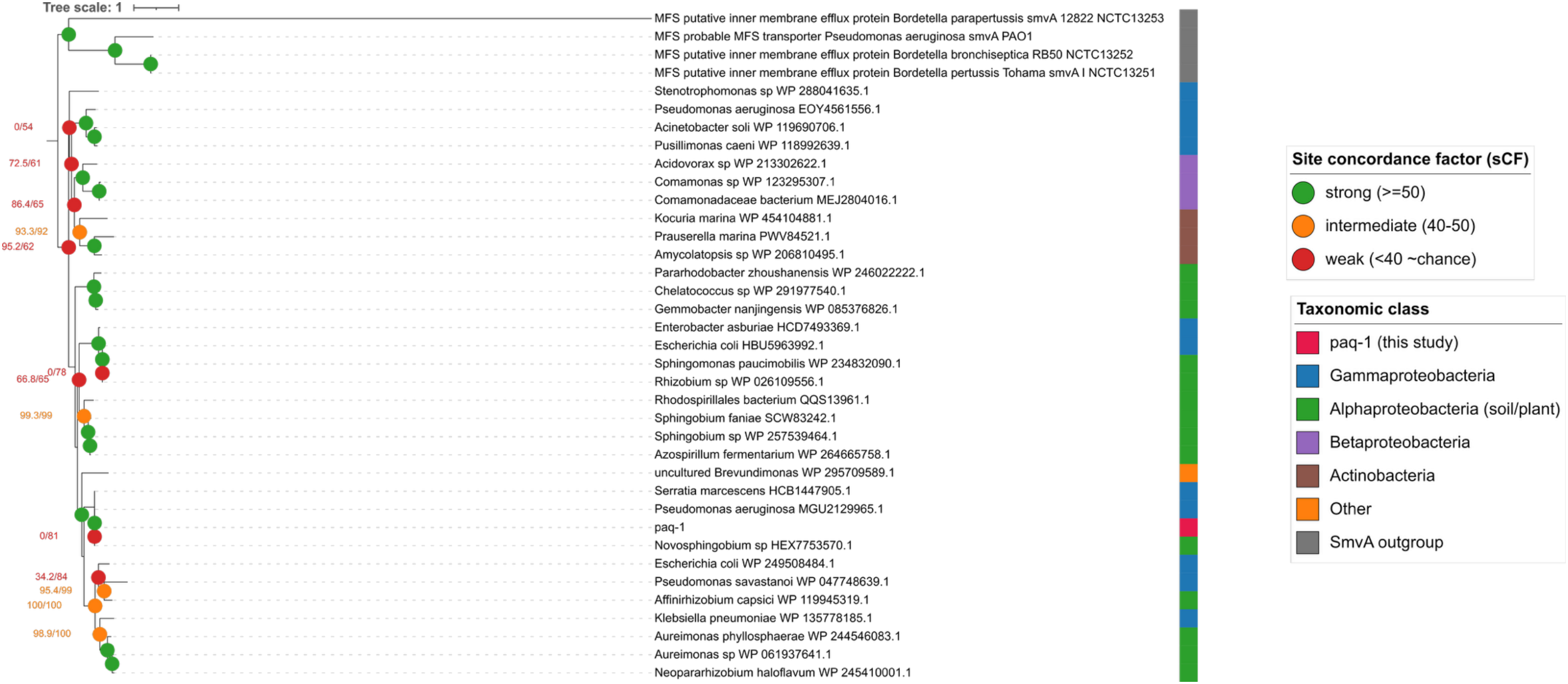
Maximum-likelihood phylogeny of paq-1 and related MFS transporters. The tree was inferred from a codon-based nucleotide alignment of *paq-1* and homologues sampled across the full range of sequence identity, together with SmvA sequences used as an outgroup, after dereplication at 99.5% identity (n = 37). The alignment was generated with MACSE v2.07, poorly aligned columns were removed with trimAl v1.5.rev1 (-gt 0.2), and the tree was inferred with IQ-TREE v3.1.2 under a partitioned model with the three codon positions as separate partitions (best-fit models selected by ModelFinder, BIC), with 1,000 ultrafast bootstrap (UFBoot) and 1,000 SH-aLRT replicates. The tree was rooted on a restricted SmvA outgroup (Bordetella spp. and Pseudomonas aeruginosa PAO1 SmvA); midpoint rooting yielded a congruent root. Coloured strips indicate the taxonomic class of each sequence. Node circles are coloured by site concordance factor (sCF): green, sCF ≥ 50; orange, 40–50; red, < 40 (close to the ∼33% expected by chance). For nodes with sCF < 50, SH-aLRT/UFBoot values are shown.

The origin of *paq-1* therefore cannot be assigned to a single taxon on phylogenetic grounds alone. Nevertheless, three independent lines of evidence converge on an environmental, soil- and plant-associated origin. First, across both outgroup and midpoint rooting, the most divergent and basal lineages consistently corresponded to high-GC, soil- and rhizosphere-associated Alphaproteobacteria (e.g. *Sphingobium*, *Xanthobacter*, *Azospirillum*, *Mesorhizobium*), rather than to clinical Enterobacterales. Second, the high GC content of *paq-1* (overall 63.8%, GC3 = 74.8%) is incompatible with its low-GC enterobacterial hosts and consistent with acquisition from a high-GC environmental organism. Third, *paq-1* was recovered predominantly from environmental and plant-associated bacteria in public databases. Together, these observations suggest that *paq-1* originates from the rhizosphere-associated microbiota and has been mobilized and disseminated, through recent horizontal transfer, into clinically relevant Enterobacterales.

In contrast, *aroAII* fell unambiguously within a monophyletic class II clade, strongly separated from the class I outgroup (SH-aLRT/UFBoot/sCF = 100/100/96.9) confirming the class II assignment obtained independently with EPSPSClass (16) (Figure 4). Within this clade, the vast majority of homologues derived from environmental bacteria, including marine, methanotrophic and sulfur-oxidizing taxa, with almost no clinical Enterobacterales other than the query. AroAII itself formed an isolated lineage, sharing high identity with only two sequences (∼93%) before a marked divergence gap, and was clearly distinct from the canonical class II references CP4. These results suppose that *aroAII* is a pre-existing, environmentally derived class II EPSPS recently acquired by *K. pneumoniae*, rather than a recently evolved or clinically circulating determinant although the precise donor lineage could not be pinpointed.

**Figure 4:**
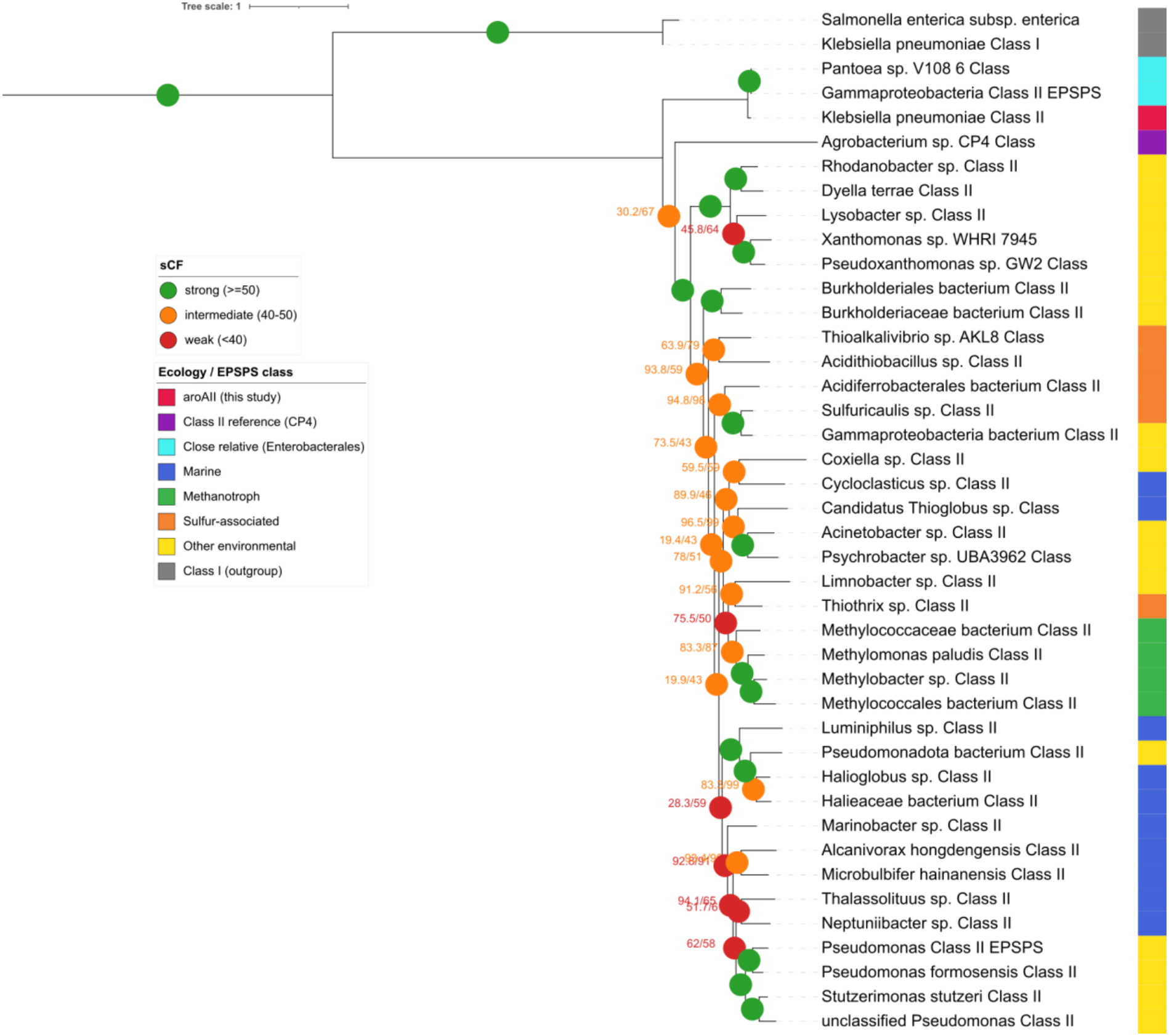
Maximum-likelihood phylogeny of AroAII within the EPSPS family. Amino acid sequences of AroAII and its homologues were retrieved from the NCBI non-redundant database (blastP; n = 42); bifunctional homologues (prephenate dehydrogenase/EPSPS fusions) were trimmed to their EPSPS domain prior to analysis. A class II reference enzyme (CP4 from Agrobacterium sp. CP4) was included, and two class I EPSPS (K. pneumoniae and Salmonella Typhimurium) were used as an outgroup. Sequences were aligned with MAFFT v7.526 (L-INS-i), poorly aligned columns were removed with trimAl v1.5.rev1 (-gt 0.2), and the tree was inferred with IQ-TREE v3.1.2 under the Q.PFAM+I+G4 model selected by ModelFinder (BIC), with 1,000 ultrafast bootstrap (UFBoot) and 1,000 SH-aLRT replicates. The tree was rooted on the class I outgroup. Node circles are coloured by site concordance factor (sCF: green ≥ 50; orange 40–50; red < 40); SH-aLRT/UFBoot are shown for nodes with sCF < 50. Leaf colours indicate ecological category and EPSPS class.

### Paraquat exposure co-selects antibiotic resistance

We investigated the co-selection of *sul-1* and *paq-1* under paraquat pressure by determining the conjugation transfer rate of the human isolate *K. variicola* QA3431 with and without paraquat. The transfer rate increased ∼39-fold under paraquat selection (3.9 × 10⁻⁶) compared with the paraquat-free control (1.01 × 10⁻⁷), suggesting that paraquat exposure may promote plasmid transfer. Moreover, sulfamethoxazole and sulfadiazine MICs increased from 8 to 1,000 µg/mL and from 30 to >1,000 µg/mL, respectively, between *E. coli* J53 and the transconjugant, confirming that the transconjugant acquired sulfonamide resistance co-selected under paraquat exposure alone.

We then analysed the genetic environment of the *paq-1* sequences retrieved by blastP. *paq-1* was co-localized with clinically important antimicrobial resistance genes — notably *bla*_NDM-1_, *bla*_CTX-M-15_, *tetA*, *msrE*, *sul1* and *mcr-9*, conferring resistance to carbapenems, extended-spectrum cephalosporins, tetracyclines, macrolides, sulfonamides and colistin, respectively — and with several mobile genetic elements (Table S5).

## Discussion

Microbial populations are highly exposed to a variety of pollutants, including antimicrobials, antiseptics, heavy metals and pesticides. Here, investigating resistance to six pesticides extensively used in Thailand, we identified two determinants co-localized on a composite transposon in *Klebsiella* strains from healthy farmers: *paq-1*, conferring paraquat resistance, and *aroAII,* a class II EPSPS with low glyphosate susceptibility.

Bacterial resistance to paraquat was previously known to operate at two levels: the ancestral, downstream oxidative-stress response epitomized by SoxRS ^24^, and broad-spectrum efflux by the chromosomal SmvA pump ^25^. Against this background, *paq-1* represents a third, distinct strategy. Although it belongs to the same MFS family, *paq-1* shares only ∼35% amino acid identity with characterized SmvA pumps, a level of divergence typical of functionally distinct transporters within the superfamily and indicating that *paq-1* is a distinct determinant rather than an SmvA orthologue. Beyond this sequence divergence, *paq-1* differs from the ancestral chromosomal pumps in two functional respects. First, it is specialized: its expression altered the MIC of paraquat but of none of the other compounds tested, including quaternary ammonium compounds and antiseptics — in contrast to the broad substrate range of SmvA ^25^. Second, it is mobilizable, being carried on a composite transposon and disseminated horizontally, whereas SmvA is a vertically inherited chromosomal gene. Such narrowing of substrate range together with acquisition of mobility support the hypothesis of a selection under the specific and recent pressure exerted by paraquat as a synthetic herbicide and, together with the near-identity of *paq-1* across distantly related genera, points to its recent emergence and dissemination. *paq-1* was invariably associated with a TetR-family transcriptional regulator, indicating that the two genes are co-mobilized as a functional unit: the TetR-like repressor probably represses pump expression in the absence of paraquat ^26^, thereby minimizing the metabolic cost of transporter production.

Enzymatic characterization showed that AroA II is catalytically active and is inhibited by glyphosate only at high concentrations, in agreement with its bioinformatic assignment to class II EPSPS; the enzymatic and sequence-based evidence therefore converge on a low glyphosate susceptibility for this enzyme. Although neither its heterologous expression nor excision of the transposon altered the glyphosate MIC, growth-curve assays in minimal medium lacking aromatic amino acids showed that *aroA*II conferred a concentration-dependent growth advantage under glyphosate, which was strongly attenuated — though not abolished — when the medium was supplemented with aromatic amino acids (Figure 1). This pattern is consistent with increased tolerance through a metabolic bypass, in which AroA II sustains flux through the shikimate pathway despite inhibition of the native enzyme. The same principle underlies glyphosate-tolerant transgenic crops, in which a class II enzyme is expressed alongside the native sensitive enzyme and maintains pathway flux, as evidenced by reduced shikimate accumulation under glyphosate exposure ^27,28^. Notably, the native EPSPS of *K. pneumoniae* has also been reported to acquire glyphosate insensitivity through active-site substitutions ^29^, suggesting two distinct routes to a comparable phenotype: mutation of the native target, or acquisition of a pre-existing insensitive enzyme.

The evolutionary trajectories of *paq-1* and *aroAII* suggest two distinct routes by which synthetic xenobiotics may shape the bacterial resistome. Bona fide *paq-1* sequences form a tight, near-identical cluster shared across at least 18 bacterial genera, clearly separated from the broader MFS family — extending to complete identity at the nucleotide level between genera as distant as *Pseudomonas*, *Enterobacter*, *Klebsiella* and *Pantoea*. The near-absence of sequence diversity points to a very recent and extensive horizontal dissemination of a single *paq-1* variant rather than to a long-diversified gene — a pattern compatible with, though not demonstrated to result from, selection by the recent use of a synthetic herbicide. In contrast, glyphosate-insensitive class II EPSPS enzymes predate the commercialization of glyphosate and occur naturally in soil bacteria, such as CP4 EPSPS from *Agrobacterium* sp. and DGT-28 EPSPS from *Streptomyces* ^30,31^. Rather than having emerged in response to glyphosate, such enzymes are therefore pre-existing determinants that may subsequently have been recruited and mobilized under selective pressure. Taken together, the co-localization of these two genes would illustrate two complementary routes of resistome evolution under agricultural xenobiotic pressure: on the one hand the recent dissemination of a mobile efflux determinant, and on the other the co-option and mobilization of a pre-existing, insensitive variant of the herbicide target.

The detection of these determinants in food products purchased in France, despite their Southeast Asian origin, underscores the international spread of these genes through the global food supply chain within a One Health framework. Consistently, *paq-1* occurs in species of clinical relevance recovered from both environmental and clinical samples, mainly in countries where paraquat use is still authorized though strictly controlled or where it has only recently been banned ^12^. Notably, paraquat persists in soil, with a reported half-life of up to several years, so that selective pressure may outlast its authorization ^32^. While this geographic distribution is compatible with a link between paraquat use and the dissemination of *paq-1*, it should be interpreted with caution, as it may also partly reflect the uneven genome-sequencing efforts across countries. The presence of these genes within the genetic backbone of clinical strains nonetheless suggests their recent recruitment, plausibly from environmental sources, through transposition under contemporary selective pressures, raising concerns regarding pesticide resistance, food safety and human health.

Most importantly, we provide direct experimental evidence that pesticide pressure can co-select antibiotic resistance. Co-selection, whereby physical linkage on a shared mobile element allows selection for one determinant to co-select the others, is well documented under antibiotic and heavy-metal pressure ^33,34^, but largely in clinical settings ^35^. Here, conjugative transfer of the *sul1*-bearing plasmid increased ∼39-fold under paraquat alone, with concomitant acquisition of sulfonamide resistance. This is notable because *sul* genes persist even where sulfonamide levels are low ^36,37^, suggesting that their maintenance may be sustained by alternative selective pressures, of which agricultural pesticide exposure could be one. The co-occurrence of the *mer* operon within the same transposon, a classical feature of *sul1*-carrying MGEs, may further stabilize this platform ^38,39^. Some host plasmids also carried clinically critical resistance genes, including *bla*_NDM-1_, *bla*_CTX-M-15_ and *mcr-9*. Because *paq-1* and such genes can be physically linked, pesticide-driven co-selection could in principle contribute to their spread where the corresponding antibiotics are scarce, although our data directly concern sulfonamide resistance and any extension to carbapenem resistance remains inferential.

Altogether, this study provides definitive experimental evidence that an agricultural herbicide drives the co-selection and horizontal dissemination of critical clinically relevant antibiotic resistance. The discovery of *paq-1* uncovers a previously unrecognized mechanism linking pesticide exposure to global AMR, establishing industrial agriculture as a potent, yet underappreciated, driver of the environmental resistome. These findings broaden the One Health paradigm by demonstrating that non-antibiotic chemicals can contribute to the emergence and spread of AMR, emphasizing the urgent need to integrate pesticide stewardship into global AMR surveillance, risk assessment, and mitigation strategies.

## Finding information

This work was supported by the French Government under the « Investissements d’avenir » (Investments for the Future) program managed by the Agence Nationale de la Recherche (ANR, fr: National Agency for Research), (reference: Méditerranée Infection 10-IAHU-03). This work was supported by Région Provence Alpes Côte d’Azur and European funding FEDER PRIMI.

This project is supported by the French ANR FutureHealthSEA (ANR-17-CE35-0003-02) to AK, KC and SM.

## Acknowledgment

We thank Dr Muriel Masi and Dr Anne Davin-Regli for their valuable advice and critical reading of this manuscript. During the preparation of this work, the authors used Claude (Anthropic) Opus 4.8 to assist with language editing, manuscript structuring and figure preparation. The author reviewed and edited the content as needed and takes full responsibility for the content of the publication.

## Transparency declaration

The authors declare no conflict of interest.

## Authors’ contributions

S.A.B. and J.M.R. conceived and designed the study. A.K., K.C. and S.M. obtained ethical approval and performed the sampling. H.M., A.H., H.Z. and L.H. designed and performed the *in vitro* experiments and interpreted the data. H.M., A.H., T.V. and S.A.B. performed the *in silico* analyses and interpreted the data. V.M. guided the evolutionary analysis. A.H., L.P. and S.A.B designed the enzymatic activity assays. A.H. and L.P. performed the enzymatic activity assays. H.M., A.H., and S.A.B. drafted the manuscript. S.M., S.A.B. and J.M.R. critically revised the manuscript. All authors read and approved the final version.

## List of supplementary tables

**Table S1:** Genomic results of strains sequenced in this study.

**Table S2:** Pesticides, antiseptic, efflux pump inhibitors and antibiotic susceptibility MIC for *E. coli* BL21 and *paq-1* expressing *E. coli* BL21. MIC of all other molecules in μg/mL. except for GBF-MIC in mg/mL.

**Table S3:** List of complete genomes harbouring *paq-1* blastn

**Table S4:** List of complete genomes harbouring *aroAII* blastn

**Table S5:** Blastp analysis of Paq-1 protein sequence in NCBI database

**Table S6:** List of the total of 159 various types of food samples collected from different regions in this study

**Table S7:** Primers used in Real-time PCR to detect *paq-1* and the *class II* aroA genes

## List of supplementary figures

**Figure S1:**
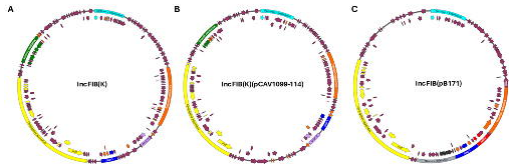
Plasmids carrying *paq-1* and *aroAII* genes identified in bacterial strains isolated in this study. **A) IncFIB(K)** carried by Q6065, QA3787 and Q8259. **B) IncFIB(K)pCAV1099-114** carried by Q7925, Q6071 and Q6073. **C) IncFIB(pB171)** carried by QA4225, QA4226 and QA4227

**Figure S2:**
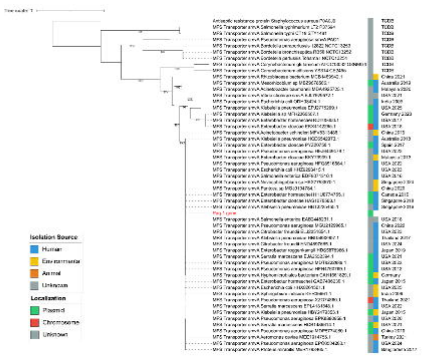
Maximum-likelihood phylogeny of the Paq-1 protein within the SmvA/MFS family.

**Figure S3.**
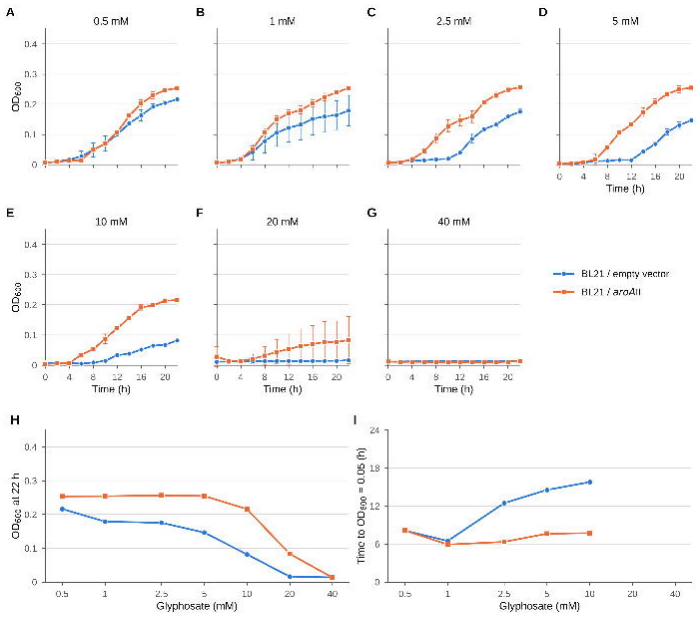
Growth of *E. coli* BL21 carrying *aroAII* or the empty vector at increasing glyphosate concentrations in minimal medium lacking aromatic amino acids. (A to G) Blank-corrected growth curves at the indicated concentrations for BL21 harbouring the *aroAII*-expressing plasmid (orange squares) or the empty vector (blue circles); neither strain grew at 40 mM. (H) OD600 reached after 22 h as a function of glyphosate concentration. (I) Time required to reach an OD600 of 0.05, used as a proxy for the onset of exponential growth; this threshold was not reached above 10 mM. Values are means of three replicates ± SD, where error bars are smaller than the symbols, they are not visible. All values were corrected for the sterile-medium control, which showed no increase over the 22-h period.

**Figure S4.**
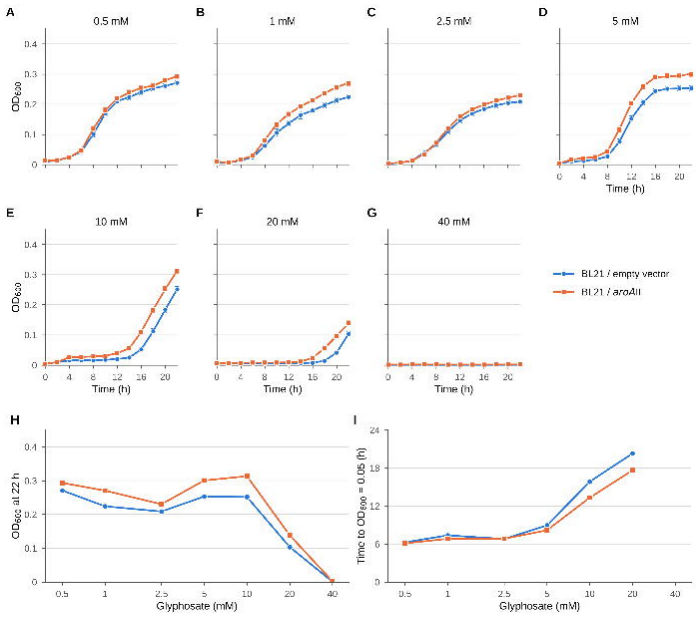
Growth of *E. coli* BL21 carrying *aroAII* or the empty vector at increasing glyphosate concentrations in minimal medium supplemented with aromatic amino acids. (A to G) Blank-corrected growth curves at the indicated concentrations for BL21 harbouring the aroAII-expressing plasmid (orange squares) or the empty vector (blue circles); neither strain grew at 40 mM. (H) OD600 reached after 22 h as a function of glyphosate concentration. (I) Time required to reach an OD600 of 0.05, used as a proxy for the onset of exponential growth; this threshold was not reached above 10 mM. Values are means of three replicates ± SD, where error bars are smaller than the symbols, they are not visible. All values were corrected for the sterile-medium control, which showed no increase over the 22-h period.

