## Supplementary material for "*paq-1*, a novel mobilizable Paraquat resistance gene, drives herbicide-mediated co-selection of Antimicrobial Resistance": Supplumentary Figure

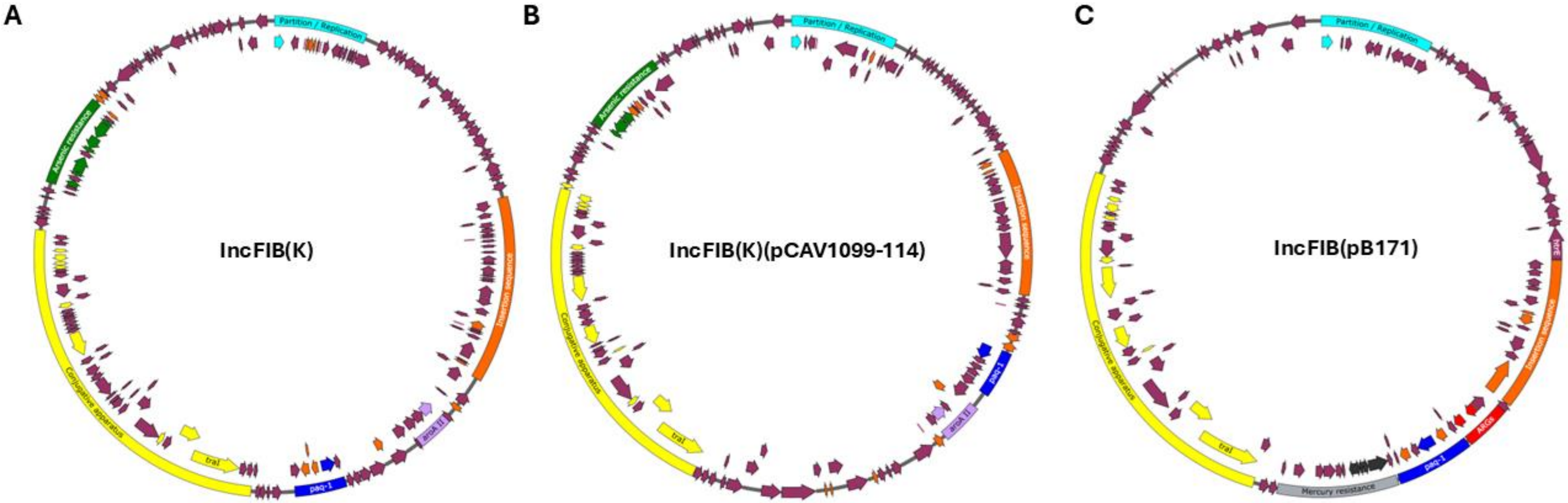


**Figure S1**. Structure of the plasmids carrying *paq-1* and *aroA*II identified in the strains isolated in this study. (A) **IncFIB(K)** plasmid from strains Q6065, QA3787 and Q8259. (B) **IncFIB(pCAV1099-114)** plasmid from strains Q7925, Q6071 and Q6073. (C) IncFIB(pB171) plasmid from strains QA4225, QA4226 and QA4227. Arrows indicate predicted coding sequences, coloured according to functional category.

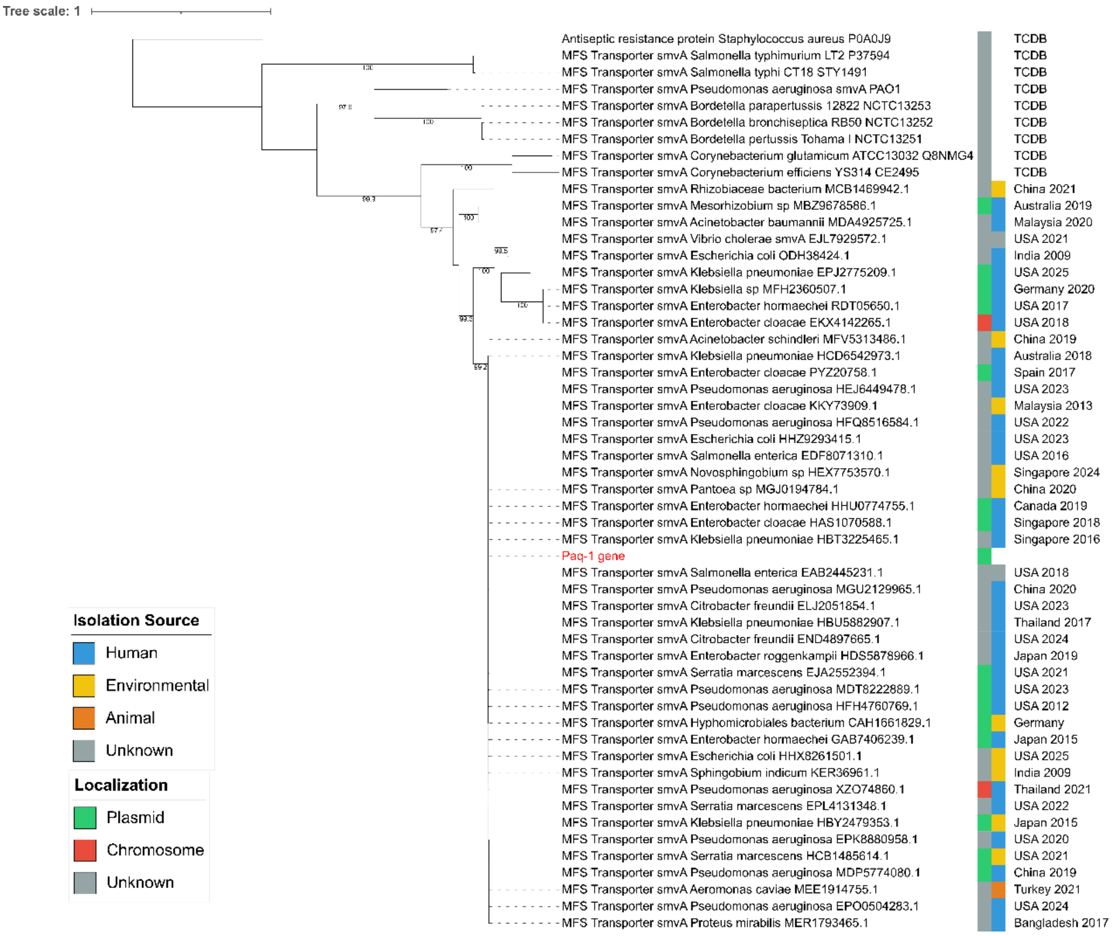


**Figure S2. Maximum-likelihood phylogeny of the Paq-1 protein within the SmvA/MFS family.** Amino acid sequences of Paq-1 and its homologues were retrieved from the NCBI non-redundant protein database, together with reference SmvA and related MFS transporters obtained from TransportDB 2.0 and TCDB, used as an outgroup. Representative sequences were selected to cover the taxonomic breadth of the homologues, deliberately retaining identical sequences from different genera to illustrate the taxonomic range of dissemination (n = 54). Sequences were aligned with MAFFT v7.526 (L-INS-i), poorly aligned columns were removed with trimAl v1.5.rev1 (-gt 0.2), and a maximum-likelihood phylogeny was inferred with IQ-TREE v3.1.2 under the LG+F+G4 substitution model selected by ModelFinder (BIC), with 1,000 ultrafast bootstrap (UFBoot) and 1,000 SH-aLRT replicates. The tree was rooted on the divergent SmvA outgroup and visualized in iTOL v7.6. Branch support is shown as SH-aLRT/UFBoot; branches were considered well supported at SH-aLRT $\geq$ 80% and UFBoot $\geq$ 95%. Next to each taxon, the first coloured strip indicates the genomic location of the *paq-1*-encoding gene, followed by the isolation source, the geographical origin and year of sample collection.

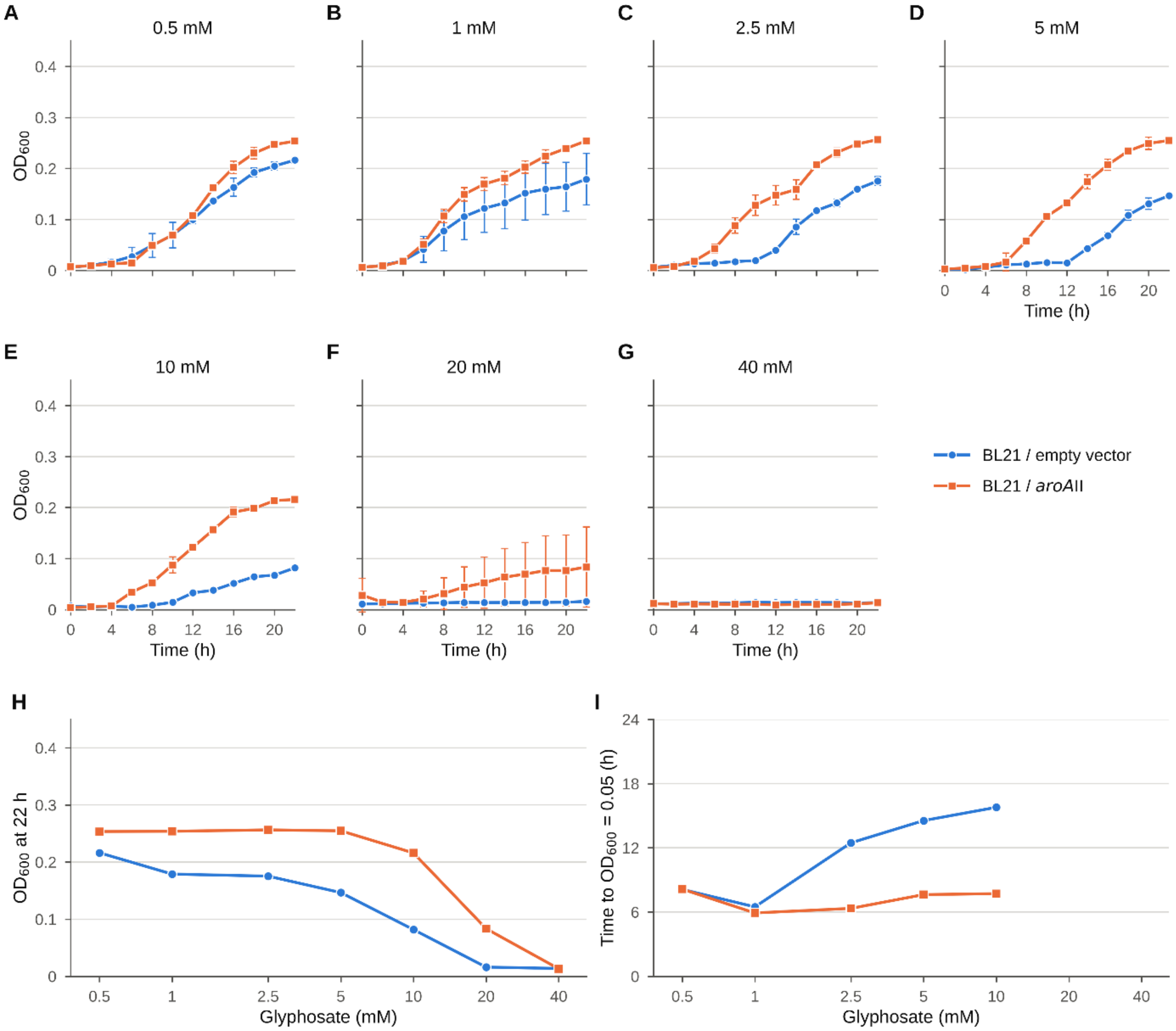



**Figure S3.** Growth of *E. coli* BL21 carrying *aroAII* or the empty vector at increasing glyphosate concentrations in minimal medium lacking aromatic amino acids. (A to G) Blank-corrected growth curves at the indicated concentrations for BL21 harbouring the *aroAII*-expressing plasmid (orange squares) or the empty vector (blue circles); neither strain grew at 40 mM. (H) OD600 reached after 22 h as a function of glyphosate concentration. (I) Time required to reach an OD600 of 0.05, used as a proxy for the onset of exponential growth; this threshold was not reached above 10 mM. Values are means of three replicates ± SD, where error bars are smaller than the symbols they are not visible. All values were corrected for the sterile-medium control, which showed no increase over the 22-h period.

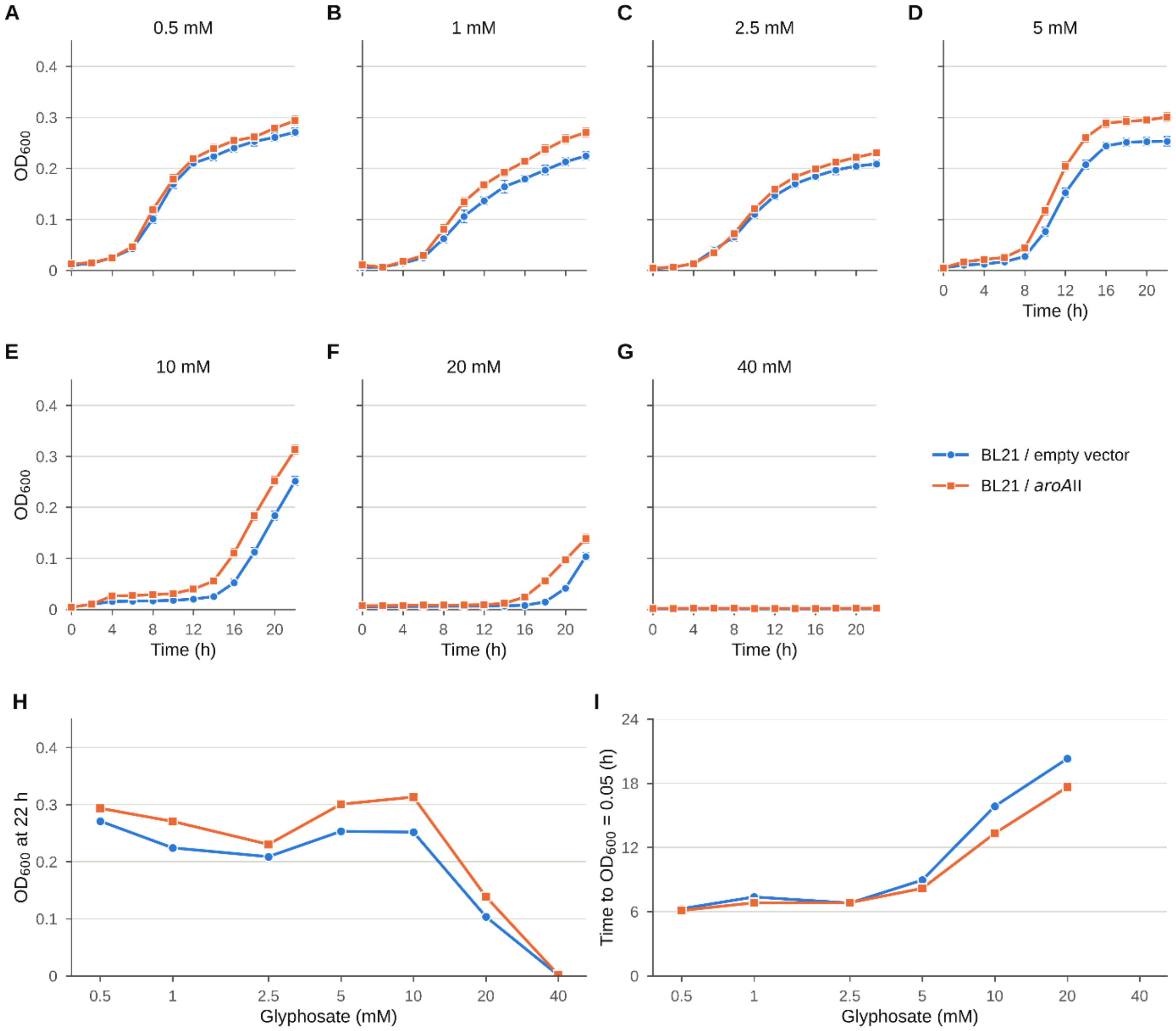


**Figure S4.** Growth of *E. coli* BL21 carrying *aroAII* or the empty vector at increasing glyphosate concentrations in minimal medium supplemented with aromatic amino acids. (A to G) Blank-corrected growth curves at the indicated concentrations for BL21 harbouring the *aroAII*-expressing plasmid (orange squares) or the empty vector (blue circles); neither strain grew at 40 mM. (H) OD600 reached after 22 h as a function of glyphosate concentration. (I) Time required to reach an OD600 of 0.05, used as a proxy for the onset of exponential growth; this threshold was not reached above 10 mM. Values are means of three replicates ± SD, where error bars are smaller than the symbols they are not visible. All values were corrected for the sterile-medium control, which showed no increase over the 22-h period.
